# Excitability–bistability coupling unifies relapse activity and progression independent of relapse activity in multiple sclerosis

**DOI:** 10.64898/2026.12.18.775185

**Authors:** Xinyang Weng, Qi Ouyang, Hongli Wang

## Abstract

Multiple sclerosis (MS) is characterized by acute inflammatory relapses, focal demyelination, and irreversible progressive neurodegeneration. While current disease-modifying therapies effectively suppress clinical relapses and inflammatory activity, neurological disability continues to accrue as progression independent of relapse activity (PIRA), whose underlying mechanistic basis remains poorly defined. To address this gap, we develop a coarse-grained model that couples acute inflammation with chronic neurodegeneration. Analysis reveals that the dynamical origins of MS lie in the coupling of excitability in the acute inflammatory module and the bistability arising from positive feedback within the chronic neurodegenerative module. Noise-driven excitability bursts of acute relapse drive chronic neurodegenerative injury, and the accumulated damage in turn disrupts the excitability of the acute inflammation. Dynamically, MS is characterized by a two-stage evolution from the excitable low-damage state toward a high-damage state with abolished excitability. This quantitative framework clarifies the dynamical origin of PIRA and provides a unified understanding of the mechanisms underlying the clinically heterogeneous spectrum of MS, including relapsing-remitting MS (RRMS), secondary progressive MS (SPMS), the RRMS-to-SPMS transition, primary progressive MS (PPMS), and benign MS.

## 1. Introduction

Multiple sclerosis (MS) is a chronic debilitating disorder of the central nervous system (CNS) pathologically characterized by acute inflammatory relapses, focal demyelination, and progressive neurodegeneration [1,2]. Traditionally conceptualized as an autoimmune inflammatory condition, the early phase of MS is predominantly driven by autoreactive effector T-cell infiltration into the CNS, which triggers recurrent clinical relapses and the formation of focal demyelinating lesions. Over the past three decades, disease-modifying therapies (DMTs) have substantially advanced the clinical management of MS by enabling robust control of inflammatory relapses [3,4]. Despite marked improvements in relapse suppression, DMTs fail to halt the long-term accumulation of neurological disability. Most patients with relapsing-remitting MS (RRMS) eventually transition to secondary progressive MS (SPMS) after years of relapsing-remitting disease activity, whereas a smaller proportion of individuals exhibit progressive deterioration from disease onset, classified as primary progressive MS (PPMS). Progressive MS is typified by continuous, insidious clinical worsening in the absence of overt acute relapses, underpinned by smoldering low-grade CNS inflammation, diffuse cerebral atrophy, and impaired remyelination. Compared with relapsing MS, progressive MS remains difficult to treat – a gap in clinical management largely attributable to incomplete mechanistic understanding of its underlying pathophysiology [5,6]. Clinically, an additional subgroup of patients experiences persistent relapse without accumulating progressive neurological damage for decades. These patients, who exhibit a long-term non-progressive disease course, are described as having benign MS.

In MS, the interplay between acute inflammatory relapses and progressive neurodegeneration is intricate and time-dependent. Relapse frequency tends to decline with increasing age and disease duration [7]. Although a higher early relapse burden correlates with an increased risk of earlier disability worsening, relapses have little influence on the later rate of irreversible disability progression [8,9]. Recent clinical trial and registry analyses have formalized this dissociation as progression independent of relapse activity (PIRA), showing that confirmed disability accumulation can occur without relapses, even in early relapsing MS. In an Italian multicenter real-world cohort of 5169 patients with clinically isolated syndrome or early relapsing-remitting MS enrolled within one year of onset [10], PIRA developed in 27.6% over a mean 11.5-year follow-up versus 17.8% for relapse-associated worsening, showing insidious progression is a key driver of early disability accrual. In the Barcelona first demyelinating event cohort [11], 277 of 1128 patients experienced PIRA. Those with PIRA within the first five years had a markedly higher risk of reaching Expanded Disability Status Scale (EDSS) score of 6.0 than patients with later PIRA onset. These data suggest relapse-independent progression can arise at the earliest clinical stages and predicts poor long-term prognosis. Recent work suggests that PIRA may reflect smoldering disease activity driven by interacting chronic low-grade inflammation and neuronal dysregulation [12]. Over the past decade or more, mathematical modeling has been employed to elucidate the dynamic pathogenesis of multiple sclerosis across multiple biological scales. Models of effector and regulatory T-cell cross-regulation showed that the pattern of relapse and remission can arise from immune feedback itself, rather than from a separate external trigger for each relapse [13,14]. Agent-based, stochastic, and network models then incorporated immune-cell trafficking, cytokine signaling, blood–brain barrier permeability, inter-individual variability, and treatment perturbations to simulate relapsing disease and therapeutic responses [15,16]. Other models focused on tissue pathology, including demyelinated plaque formation, lesion expansion, remyelination failure, axonal injury, and heterogeneous brain damage trajectories [17–19]. More recently, autoimmune flares and MS relapses were framed as excitable dynamics, in which a minimal circuit of autoreactive and regulatory T cells generates abrupt, self-limited, and non-periodic inflammatory episodes in response to stochastic perturbations [20].

Despite accumulating evidence that both inflammatory activity and neurodegenerative damage contribute to disability in MS, the mechanisms that drive progression independent of relapse activity remain elusive. In particular, it is unclear how this dissociation between acute inflammatory relapses and progressive neurodegeneration occurs. The central question concerns how to achieve a unified understanding of the mechanisms underlying the clinically heterogeneous spectrum of MS, including RRMS, SPMS, PPMS, and benign MS. In this study, we develop a dynamical model that couples an excitable inflammatory circuit to a slow glial–axonal damage circuit. The inflammatory module generates relapse-associated immune bursts, whereas the neurodegenerative module links axonal injury, damage-associated signals, oxidative stress, and glial activation into a self-reinforcing loop. Analysis indicates that the dynamical origin of multiple sclerosis lies mainly in the coupling between excitability within the acute inflammatory module and bistability rooted in the positive feedback within the chronic neurodegenerative module. Excitability bursts on the fast timescale drive chronic neurodegenerative injury in a pulsed manner, and the accumulation of this injury in turn disrupts the excitability of the acute relapse module. We show that relapses act not as simple additive damage, but push the dynamics entering into a high-damage state. Once this state is reached, progression is maintained by a self-sustaining glial–axonal damage feedback loop and no longer requires ongoing relapse activity. Thus, PIRA emerges as the clinical manifestation of a dynamical uncoupling between relapse-associated inflammation and chronic neurodegenerative progression. The model provides a quantitative explanation for PIRA and offers a unified dynamical view of RRMS, SPMS, the RRMS-to-SPMS transition, PPMS, and benign MS.

## 2. Model

Progressive multiple sclerosis (MS) is pathologically defined by persistent central nervous system (CNS) inflammation and progressive neuroaxonal damage, driven by crosstalk between activated glia and susceptible neural tissue [6]. At chronically inflamed borders of white-matter lesions, activated microglia and reactive astrocytes coincide with ongoing demyelination and axonal degeneration [21]; diffuse microglial activation also spreads into normal-appearing white matter alongside slowly evolving axonal injury [22]. Demyelination and oxidative stress impair axonal and neuronal function, rendering them prone to degeneration [23–27]. Tissue injury sustains local inflammation via damage-associated molecular patterns (DAMPs), which activate microglia and boost CNS innate immune signaling [28]. Activated microglia and macrophages produce reactive oxygen species (ROS) that harm axons, while neuronal mitochondrial dysfunction further elevates ROS, forming the self-amplifying glial–axonal injury circuit in Figure 1a [29]. Acute MS inflammation features T-cell infiltration, with clonally expanded T cells found in actively demyelinating lesions [30]. Myelin-reactive effector T cells trigger CNS inflammation, whereas regulatory T cells expand in inflamed tissue to suppress effector immunity and promote recovery [31,32].

**Figure 1.**
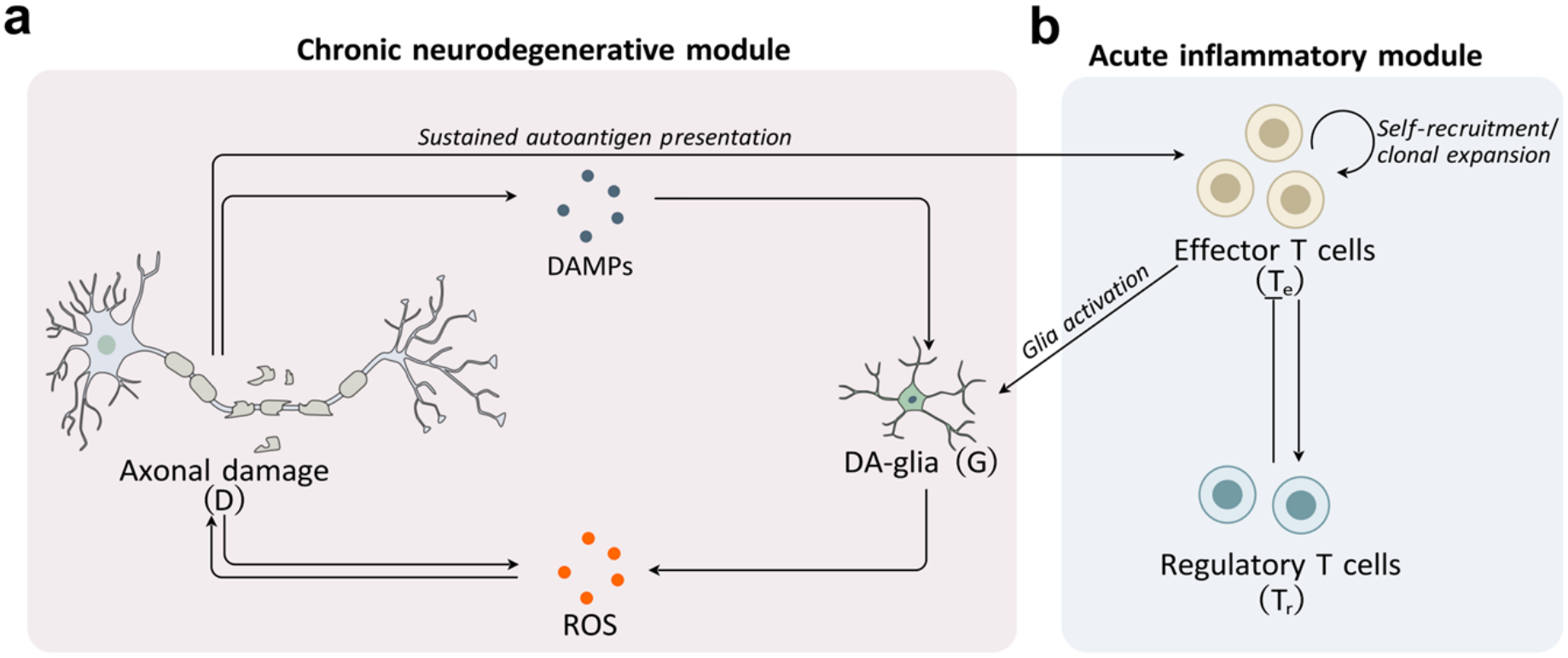
Schematic diagram of the two-module interaction network in multiple sclerosis. (a) Chronic neurodegenerative module. Axonal injury (D) triggers release of damage-associated molecular patterns (DAMPs). DAMPs drive the formation of disease-associated glia (DA-glia, G) that enhance reactive oxygen species (ROS) generation. ROS aggravates axonal injury, establishing a glia–axon positive-feedback injury loop. (b) Acute inflammatory module. Effector T cells (T_e_) generate positive feedback via cooperative self-recruitment or clonal expansion and promote the recruitment of regulatory T cells (T_r_). Regulatory T cells suppress effector T cell expansion, forming a time-delayed negative feedback loop that ultimately terminates inflammatory events. The two modules are coupled: axonal injury boosts effector T-cell input through persistent self-antigen presentation, while effector T cells activate disease-associated glial cells, linking the acute inflammatory module to the chronic injury module. Activation is denoted by arrowheads; inhibition is denoted by blunt (⊥) ends.

Our model does not intend to incorporate the detailed cellular and spatial complexity of MS lesions, but rather uses a simplified framework to capture the minimal feedback structure required to study how relapse-like inflammation and progressive glial–axonal damage interact. MS activity in CNS unfolds on at least two timescales: acute inflammatory relapses are discrete clinical episodes of focal CNS demyelination that typically evolve over days and are followed by recovery or remission over weeks to months, whereas progressive disability results from a slower accumulation of CNS damage over several years. As demonstrated in Figure 1, the MS interaction network considered here is composed of two modules: a chronic neurodegenerative module that captures slow glial–axonal damage accumulation (module a) and an inflammatory module that generates relapse-like activity (module b). The chronic neurodegenerative module contains four nodes: the axonal damage (D), damage-associated molecular patterns (DAMPs), reactive oxygen species (ROS), and the disease-associated glia (G). The axonal damage releases DAMPs, which can be cleared by glia through a saturable process. DAMPs and activated glia promote oxidative stress, represented by ROS. ROS further increases axonal damage, creating a positive feedback loop between tissue injury and oxidative stress. DAMPs also amplify disease-associated glial activation, whereas glial activity decays in the absence of continued stimulation. This module represents the long-term smoldering tissue injury and slow neurodegenerative progression. The short-term acute inflammatory module consists of autoreactive effector T (Te) cells and regulatory T (Tr) cells. Effector T cells that localize in MS lesions and also infiltrate the CNS via the blood-brain barrier or the blood-spinal cord barrier receive basal autoreactive input and damage-dependent stimulation, and undergo self-amplifying clonal expansion which is limited by a carrying capacity and counteracted by regulatory T cells. The two modules are coupled through reciprocal interactions between CNS tissue damage and immune activation. In the chronic neurodegenerative module, axonal damage generates damage-associated signals and exposes CNS-derived antigens, which provide sustained autoantigenic stimulation to autoreactive effector T cells in the acute inflammatory module. In turn, activated effector T cells feed back onto the chronic module by promoting disease-associated glial activation, thereby linking relapse-like inflammatory activity to glial–axonal tissue injury.

The dynamic interactions in the network of Figure 1 can be described by the following set of coupled ordinary differential equations (ODEs),

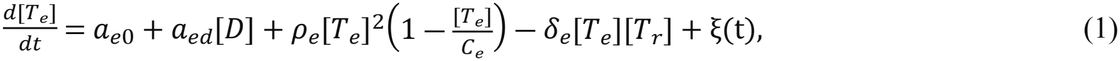

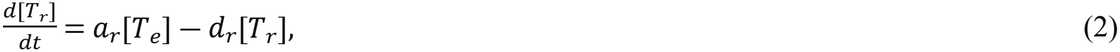

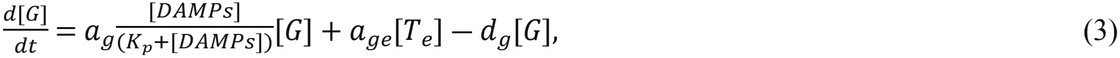

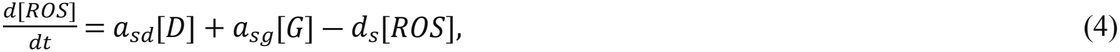

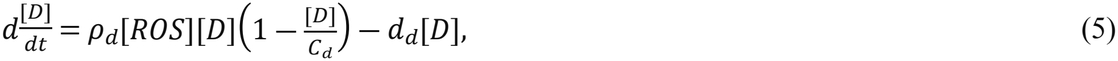

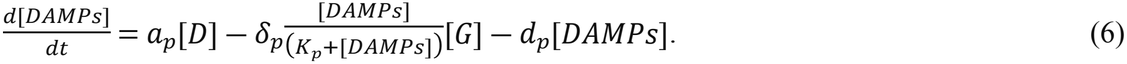

where [T_e_] and [T_r_] denote the concentrations of effector and regulatory T cells, respectively, which are associated with acute inflammatory infiltration and CNS lesion localization; [D] is for the level of axonal damage; [DAMPs] is the concentration of damage-associated molecular patterns; [ROS] is the level of oxidative stress; and [G] represents disease-associated glial activation. In Eqs. 1 and 2 for the T_e_–T_r_ cell interaction, the parameter a_e0_ is the basal autoreactive activation rate, a_ed_ represents damage-dependent stimulation of effector T cells, ρ_e_ controls effector T-cell self-expansion, C_e_ is the effective carrying capacity, and δ_e_ represents suppression by regulatory T cells. The parameters a_r_ and d_r_ control the induction and decay of regulatory T cells, respectively. ξ(t) is the Gaussian white noise with intensity *D*_noise_. The noise represents random environmental or physiological perturbations. In Eqs. 3-6 for the chronic damage module, glial activation is amplified by DAMPs with rate a_g_, enhanced by effector T cells with rate a_ge_, and decays with rate d_g_. ROS production is driven by DAMPs and disease-associated glia with rates a_sd_ and a_sg_, and ROS decays with rate d_s_. Axonal damage grows in response to ROS with maximal rate ρ_d_, half-saturation constant *K*_s_, and carrying capacity *C*_d_, whereas *d*_d_ represents repair or removal of damaged tissue. The parameter *a*_p_ controls DAMP production from axonal damage, *δ*_p_ represents glial clearance of DAMPs, and *d*_p_ is the spontaneous decay rate of DAMPs. Unless otherwise specified, the parameters used in the model are shown in Table S_1_ in Supporting information. Equations 1–6 describe the complex dynamics that involves multiscale processes. Effector and regulatory T cells evolve on the scale of weeks to months, consistent with the typical time of relapse and remission. By contrast, axonal damage and disease-associated glia evolve over years, in accordance with the slow progression of tissue injury. ROSs and DAMPs as rapid intermediates that transmit oxidative stress and damage involve much faster biochemical processes with time ranging from seconds to hours. and serve as Thus, the model is a multiscale nonlinear system in which fast inflammatory and biochemical processes can perturb, but do not fully determine, the slow evolution of neurodegenerative damage. The timescale separation in the model allows us to conveniently employ the adiabatic approximation to analyze its dynamic behavior.

## 3. Results

### 3.1 Axonal damage modulates excitability loss in acute MS relapses

Given that the acute inflammatory subsystem (Eqs. 1, 2) describes relatively fast dynamic processes, we first analyze this subsystem in isolation. The slowly evolving axonal damage (i.e., variable [D] in Eq. 1) acts as a control parameter for the two-variable Tₑ–Tᵣ subsystem. Under low axonal damage conditions (Figure 2a), the Tₑ nullcline (where d[Tₑ]/dt = 0) intersects the linear Tᵣ nullcline (where d[Tᵣ]/dt = 0), generating a globally stable fixed point for the subsystem. The inverted N-shaped profile of the [Tₑ] nullcline represents a hallmark of excitable dynamics, indicating that the low-inflammatory resting state can be triggered by stochastic perturbations applied to the trigger variable Tₑ. Minor perturbations induce small-amplitude damped oscillations around the fixed point, after which the system converges back to its resting state. By contrast, sufficiently strong perturbations on [Tₑ] that surpass the excitation threshold drive a large-scale dynamical excursion of the system, as depicted by the black trajectory in Figure 2a. This excursion originates from the self-amplifying elevation of effective T cell and is subsequently terminated by the accumulation of regulatory T cells which is the restoring variable for the excitability. Following the completion of this large excursion and the system’s return to the resting state, re-excitation of the system can occur. Figure 2d presents the time series of the dynamical variables [Tₑ] and [Tᵣ] under noisy perturbations. Random intense perturbations occasionally trigger abrupt Tₑ elevation, followed by Tᵣ-mediated regulatory responses that suppress inflammatory overactivation and restore the system to the resting state (Fig. 2d). The random perturbations do not typically produce autonomous periodic oscillations; instead, relapse-like events emerge when stochastic fluctuations transiently drive the system beyond the excitation threshold. This dynamical excitability captures the core temporal characteristic of relapsing multiple sclerosis as also reported in Lebel et al. (2023), wherein disease relapses arise episodically and unpredictably rather than following a fixed endogenous biological rhythm.

**Figure 2.**
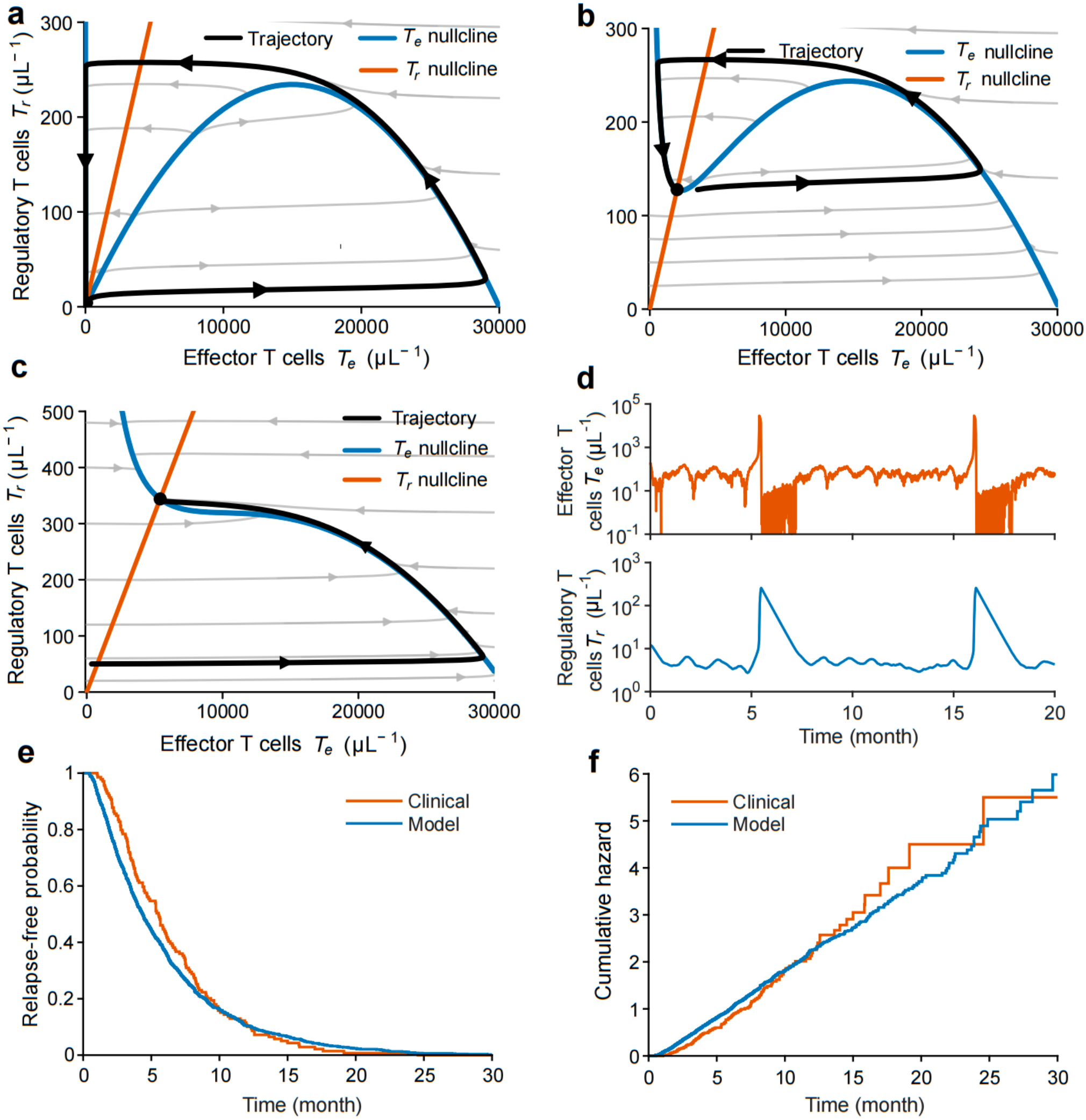
Increased axonal damage drives the acute inflammatory subsystem transit from excitable self-limited inflammation to persistent inflammation. (a) The nullclines (d[Tₑ]/dt = 0,d[T_r_]/dt = 0) and phase portrait on the T_e_–T_r_ plane at a low axonal damage. The trajectory (black line) illustrates typical excitability: the acute-relapsing subsystem is perturbed away from the low-inflammation stable equilibrium, undergoes a large self-resolving inflammatory event, and returns to the steady state. (b) The nullclines and phase portrait for a higher axonal damage, under which excitability is retained and the “inverted-N” on the T_e_ nullcline is elevated. (c) The nullclines and phase portrait for a very high axonal damage, under which the two folds of the T_e_ nullcline responsible for excitability are abolished, with the stable equilibrium elevated to a high inflammatory state. (d) Typical stochastic trajectory showing noise-triggered recurrent inflammatory events in the excitable regime. (e) Kaplan–Meier estimates of relapse-free probability derived from 1000 stochastic simulation runs (blue) within the excitable regime, compared with clinical relapse data (red) [20]. (f) Nelson–Aalen cumulative hazard estimates calculated from the same datasets shown in (e). The parameters: *a*_e_=10 cells *μL*^―1^*day*^―1^ for (a, d, e, f) with *a_e_* ≡ *a_e_*_0_ + *a_ed_*[*D*], and *a*_e_ =1 × 10^4^ cells *μL*^―1^*day*^―1^ for (b) and 8 × 10^4^ cells *μL*^―1^*day*^―1^ for (c); Noise intensity *D*_noise_ =85. Other involved parameters are listed in Supporting information Table S_1_.

As seen in Eq. 1, the profile of the Tₑ nullcline depends on the slow changing axonal damage ([D]). Figure 2b depicts that as the damage accumulates, the inverted-N of T_e_ nullcline is elevated with the fold reduced. As the damage is sufficiently increased as depicted in Figure 2c, the inverted N-shaped nullcline in Figure 2a disappears and the excitability in the Tₑ–Tᵣ subsystem is lost. Trajectories under the influence of noises no longer undergo excursion-and-return dynamics around the resting state which is elevated drastically. Thus, the slow variable axonal damage ([D]) acts as a control parameter that modulates whether or not the nonlinear effector T-cell proliferation feedback produces transient immune excitability. As high axonal damage, the inflammatory process no longer generates isolated, transient acute flares, but instead enters a state of sustained low-grade activation. This dynamic shift corresponds to the transition of multiple sclerosis from the early relapsing–remitting phase (RRMS), characterized by acute relapses, to the progressive phase of the disease (particularly SPMS and the PIRA phenotype), marked by chronic compartmentalized inflammation and persistent glial cell activation. At this stage, clinical relapses often diminish or even cease, yet intra-lesional activation of T cells, microglia, and macrophages persists, driving continuous accrual of axonal injury.

In Figures 2a and 2c, the simulated concentration ranges of effector T cell are quantitatively consistent with experimental data on cell densities in MS lesion tissue. The normal-appearing white matter corresponds to a sparse infiltration state on the order of 10² cells/μL, which agrees with the simulated T_e_ cell concentration at the steady state in Figure 2a. Slowly expanding lesions (SELs) and chronic active lesions fall predominantly within an intermediate inflammatory range on the order of 10³ cells/μL, comparable to the T_e_ cell concentration at the fixed point in Figure 2c. Active lesions reach a higher inflammatory range on the order of 10⁴ cells/μL [33], as captured by the simulated peak [T_e_] values in Figure 2d.

Active lesions are most closely associated with acute inflammatory demyelination and relapse-related disease activity, whereas SELs and chronic active lesions reflect smoldering compartmentalized inflammation and are more strongly linked to progressive disability. The simple Tₑ–Tᵣ subsystem in its regime of excitability captures the clinic datasets on MS relapses. As demonstrated in Figures 2e and 2f, the relapse-free probability and cumulative hazard from 1000 stochastic simulations of Eqs. 1 and 2 agree well with those from clinical relapse data [20]. Overall, the acute inflammatory Tₑ–Tᵣ subsystem is controlled by the slower glial–axonal damage module and serves as a minimal dynamical model of non-periodic, self-limited relapse-like events in MS. As shown below, the excitability under noise drives neuronal damage and acts as a key dynamical force that promote the system transition into a persistent progressive state with high axonal damage.

### 3.2 Bistability and the driving effect of early relapse on subsequent relapse-independent progression activity in the full model

The full model (Eqs. 1–6) is next considered to examine how acute inflammatory dynamics interact with chronic neurodegenerative processes. Owing to the timescale separation in the dynamics, adiabatic approximations are applied to the relatively fast acute inflammatory dynamics (Eqs. 1 and 2) and the biochemical processes (Eqs. 4 and 6). This converts the full system into a reduced two-dimensional G-D system described by,

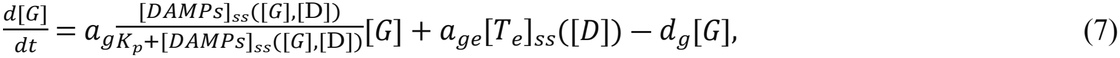

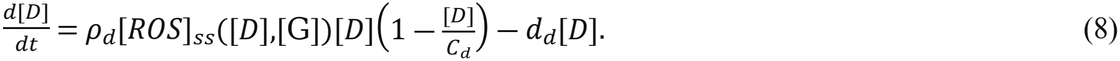

where the quasi-steady states [*DAMPs*]*_ss_* and [*ROS*]*_ss_* are given by 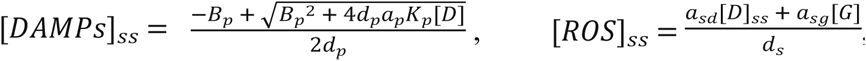, with B_p_ ≡ d_p_K_p_ + δ_p_ [G] ― a_p_[D]. The quasi-steady acute inflammatory state, which is D-dependent, is the intersection of the nullclines d[*T_e_*]/dt=0 and d[*T_r_*]/dt=0, represented by [*T_e_*]*_ss_*([*D*]) = min 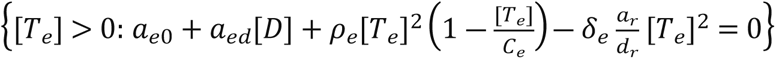 and 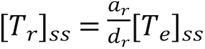. Two parameters, namely *a_ge_* that controls the T-cell-dependent glial activation rate, and *ρ_d_* that controls ROS-dependent axonal damage growth, are found to be key in determining the dynamic behavior. Figure 3a depicts three regimes corresponding to different levels of axonal damage in the *a_ge_*-*ρ_d_* parameter space. Low values of both parameters yield a single low-damage, globally attracting steady state, representing a resilient regime where glial activation and axonal injury remain constrained. High values yield only a high-damage fixed-point attractor, corresponding to a self-sustaining progressive state. In the intermediate parameter regime, the system exhibits bistability: low- and high-damage attractors coexist. Figure 3b depicts the nullclines (d[G]/dt=0) and (d[D]/dt=0) and the bistable steady states for the reduced 2-variable G-D system within the bistable regime, where the low steady state represents the compensated low-damage state (healthy state) and the high steady state represents the MS disease state in which axonal damage, DAMP-related signaling, ROS production, and disease-associated glia reinforce one another. Their basins of attraction are separated by the red separatrix and are denoted by yellow and unshaded regions, respectively. For the low- and high-monostable axonal-damage regimes presented in Figure 3a, the nullclines, stable fixed points, and their corresponding basins of attraction are illustrated in Figures 3c and 3d. The bifurcation that occurs along the two separating boundaries that divide the three distinct regimes in Figure 3a are illustrated in Figure 3e and 3f: a saddle-node bifurcation occurs at the separating boundary between the low-monostable and bistable regimes, and a transcritical bifurcation at the boundary between the bistable and high-monostable regimes.

**Figure 3.**
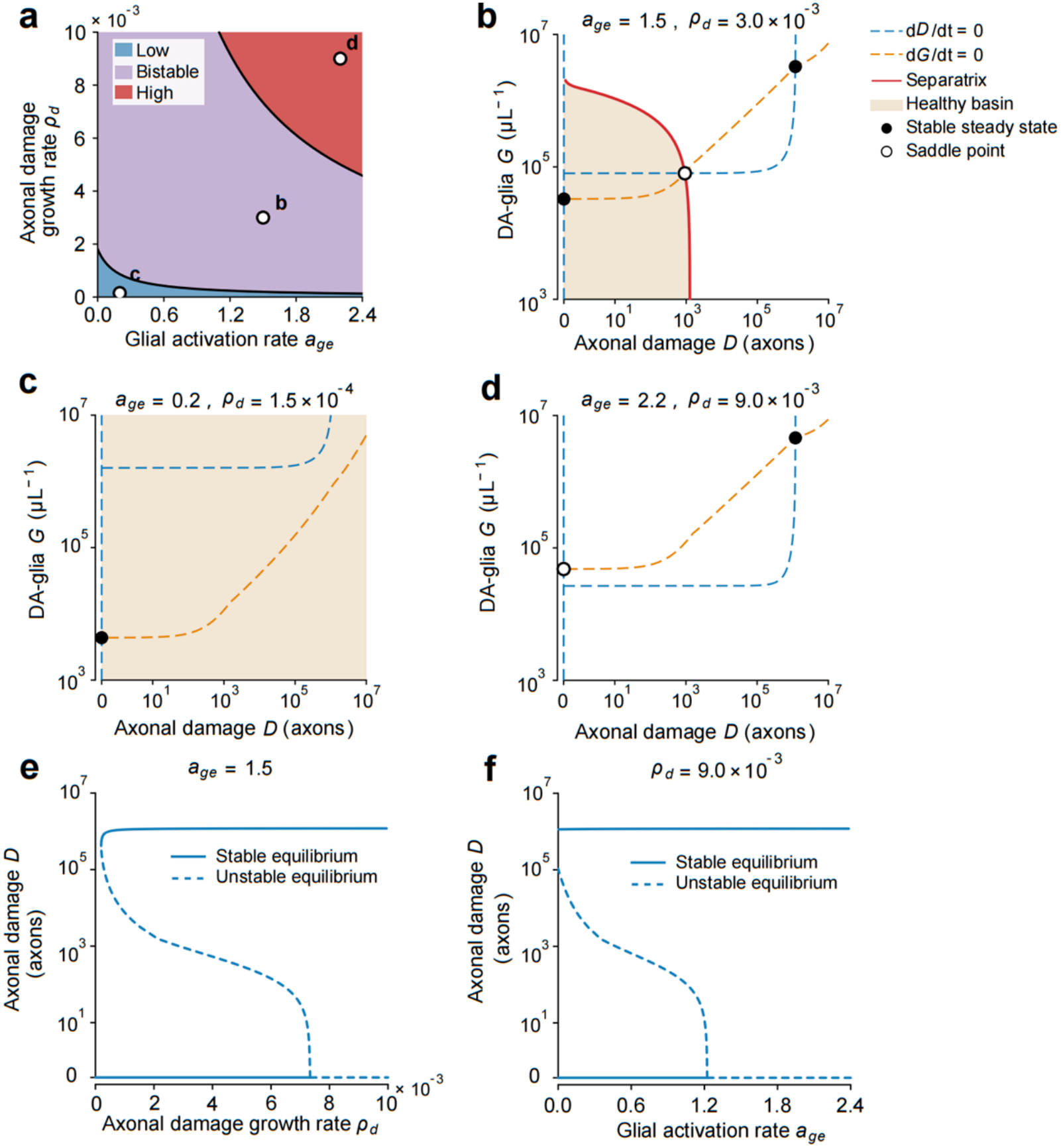
The full system exhibits three dynamical regimes: low axonal-damage, bistable, and high axonal-damage regimes. (a) Regimes of low-damage, bistable, and high-damage in the *a*_ge_–*ρ*_d_ parameter plane. (b–d) Representative nullclines and their equilibrium points for the three regimes, with parameters *a*_ge_ and *ρ*_d_ marked as “b”, “c”, and “d” in panel (a). (e) Bifurcation diagram obtained by varying *ρ*_d_ to cross the boundaries separating the three regimes in panel (a), with *a*_ge_ fixed at 1.5. (f) Bifurcation diagram obtained by varying *a*_ge_ to cross the boundary between the bistable and high axonal-damage regimes, with *ρ*_d_ fixed at 0.009. Parameters other than *a*_ge_ and *ρ*_d_ are provided in Supporting information Table S_1_.

The bistability that is dominant within the *a_ge_*-*ρ_d_* parameter space (see Figure 3a) arises from the positive feedback loop of DA-glia, ROS, axonal damage and DAMPs in the chronic neurodegenerative module. Corresponding to the bistable regime in Figure 3a, the temporal evolution of the full model is presented in Figure 4. Numerical simulations reveal that the typical evolutionary process exhibited by the system can be clearly divided into two stages. In the early stage, the trajectory evolving from the low stable steady state (health state) always exhibits violently fluctuating, irregular time evolution; subsequently, the system enters a smooth stable evolutionary stage converging to the high steady state (sustained MS disease state). In Figure 4a, the two evolutionary stages are demarcated by whether the trajectory crosses the boundary between the basins of attraction of the low and high bistable steady states. The two-stage dynamical evolution behavior is also clear in the time series of all variables depicted in Figures 4b-d. Dynamically, the two-stage evolution in the bistable region originates from the dynamic interplay between the acute inflammatory module and the chronic neurodegenerative module. During the early evolutionary phase, axonal damage is modest and the acute inflammatory module lies in the regime of excitability (see Figures 2a, 2b, and 2d). Transient bursts in [T_e_], arising from excitability and noise, act as short pulses (corresponding to acute relapses) that drive the slow dynamics of the chronic module (corresponding to focal inflammatory demyelination and relapse-associated tissue injury). Each burst in effector T cells transiently increases T_e_-dependent glial activation via the term *a_ge_*[*T_e_*] in Eq. 3, thereby delivering a brief inflammatory input to the slow damage G-D subsystem. Conversely, when accumulated axonal damage reaches a sufficiently high level, the excitable dynamics of the chronic neurodegenerative module are abolished (see Figure 2c). The chronic neurodegenerative module no longer receives bursting forcing from the acute inflammatory module, yet its self-excitation mechanism is activated, driving the system to evolve straight toward the high damage state of bistability. The two-stage evolution behavior relies on the intensity of noise that forces the acute inflammation T_e_-T_r_ module. Under a weaker noise, the system trajectory would spend more time within the basin of attraction of the low-damage state and would cross the separating boundary after the axonal damage is accumulated sufficiently.

**Figure 4.**
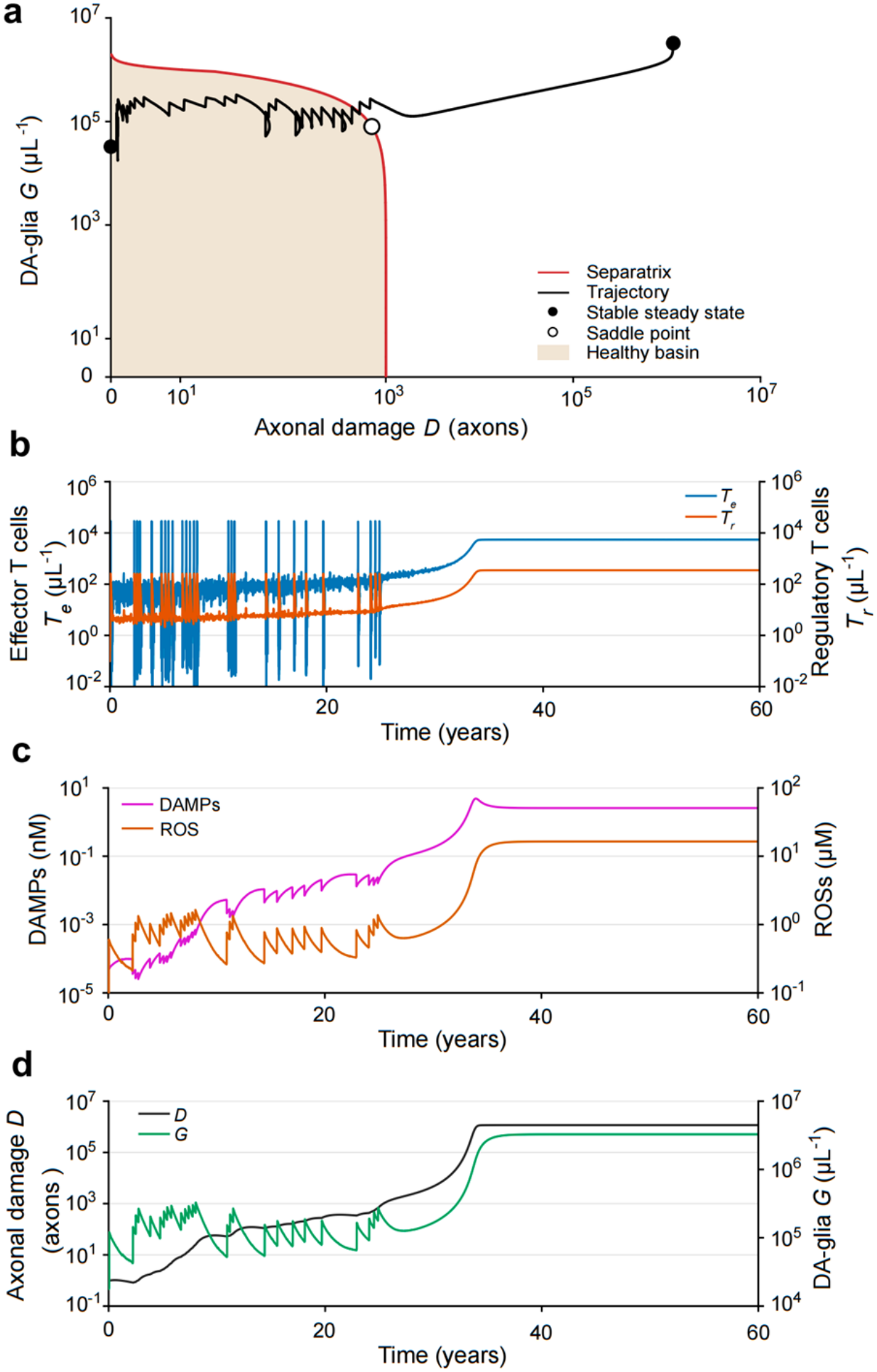
Stochastic acute inflammatory events drive damage accumulation and RRMS to SPMS transitions in the bistable regime. (a) Representative stochastic trajectory projected onto the axonal damage–DA-glia plane, illustrating a transition from the low-damage steady state to the high-damage steady state in the bistable regime. (b–d) Temporal dynamics corresponding to the trajectory shown in (a). Panels (b), (c), and (d) depict effector/regulatory T cells, DAMPs/ROS, and axonal damage/DA-glia, respectively. Parameters: *a*_ge_ =1.5, *ρ*_d_ =3.0×10^−3^, and other parameters are listed in Supporting information Table S_1_.

The results in Figure 4 provide a dynamical interpretation of how early acute relapse burden can influence the timing of the progressive transition in MS and long-term prognosis [19,34]. The two-stage evolution in the bistable regime implies the decoupling of progressive processes from relapses. This agrees with clinical observations that disability accumulation can occur independently of relapses [21,35–37]. The two-stage dynamics indicates that patients whose dynamics reside in the bistable regime may develop sustained progressive MS (corresponding to the later stage when the trajectory crosses the basin boundary) following an early persistent relapsing–remitting phase (corresponding to the early stage where the acute inflammatory module lies in the regime of excitability). This explains the dynamic mechanism by which most patients with RRMS eventually transition to SPMS after years of relapsing-remitting disease activity [34]. In this framework, PIRA emerges from the crossing of the dividing basin boundary of bistability and being trapped to the high-damage state maintained by the self-sustaining glial–axonal positive feedback.

For the monostable regime of high-axonal-damage in Figure 3a, the typical trajectory (projected onto the D–G plane) is depicted in Figure 5a, while the corresponding temporal evolution of dynamical variables is shown in Figure 5b–d. In this regime, the trajectories are trapped by the globally stable steady state of high axonal damage. DA-glia are strongly activated by effector T cells at a high rate, and axonal damage accumulates rapidly. The excitability of the T_e_–T_r_ subsystem persists under moderate axonal damage but does not exert a decisive effect on MS progression. It is abolished at sufficiently severe axonal damage, corresponding clinically to the cessation of relapses and the predominance of PIRA. Such dynamical behavior is characteristic of PPMS-like patients: clinically, a small subset of patients with MS exhibits progressive deterioration from disease onset and is classified as PPMS [38]. In the monostable regime of low axonal damage, the typical trajectory and temporal evolution of dynamical variables are similarly illustrated in Figure 5e–h. This steady state is globally stable and features a very low level of axonal damage, toward which trajectories converge rapidly. Within this low-state monostable regime, glial activation (*a*_ge_) and axonal damage (ρ_d_) occur at relatively low rates. Effector T cells have a modest impact on the chronic module, and damage accumulation is weak. While the acute inflammation module maintains excitability (i. e., relapse and remission), this excitability cannot drive progressive damage buildup and sustained disease worsening. Clinically, this may correspond to a long-term non-progressive course characterized by persistently low disability and described as benign MS, with the probability of remaining free of secondary progression for five decades after disease onset estimated at 14% among patients with an initially relapsing–remitting course [39].

**Figure 5.**
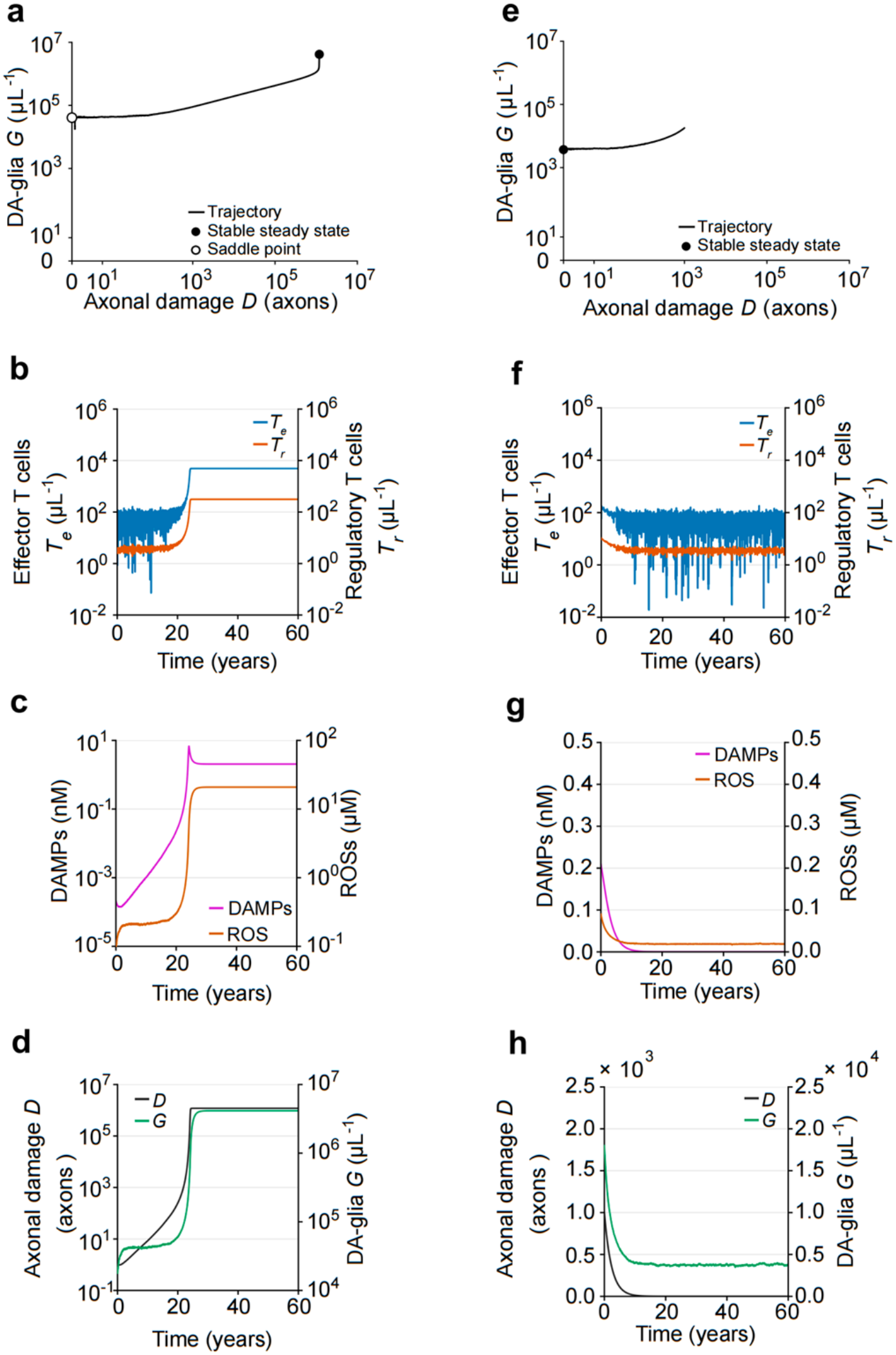
Model results for the monostable regimes associated with high and low axonal damage reproduce the dynamic characteristics of PPMS and benign MS patients. (a–d) Representative trajectories and temporal dynamics within the high-damage monostable regime, with axonal damage monotonically converging to the high-level steady state, which represents the disease progression seen in PPMS-like patients. (e–h) Representative trajectories and temporal dynamics within the low-damage monostable regime, in which axonal damage monotonically converges to the low-level steady state corresponding to the healthy state. Parameters: *a*_ge_ =2.2, *ρ*_d_ =9.0×10^−3^ for (a-d); *a*_ge_ =0.2, *ρ*_d_ =1.5×10^−4^ for (e-h). *ρ*_e_=1.35×10^−3^, and other parameters are listed in Supporting information Table S_1_.

### 3.3 Population simulations of annual relapse activity and the probability of remaining free from the high-damage state

The excitability in the acute inflammation module has been interpreted as a characteristic signature of relapsing multiple sclerosis (RRMS). That is, a single excitable loop of the acute inflammation is defined as a MS relapse. Population simulations of this acute relapses over a short time window (less than 3 years) were shown to be consistent with clinical relapse data (see Figures 2e and 2f). Next, we performed population simulations of annual relapse rates over a longer 40-year time horizon using the full model. Within the bistable region, we performed 1000 stochastic simulation runs with identical parameter values and initial conditions. The resulting annual relapse rates are shown in Fig. 6a. The annual relapse rate declined over time and agreed well with clinical observational data [40].

**Figure 6.**
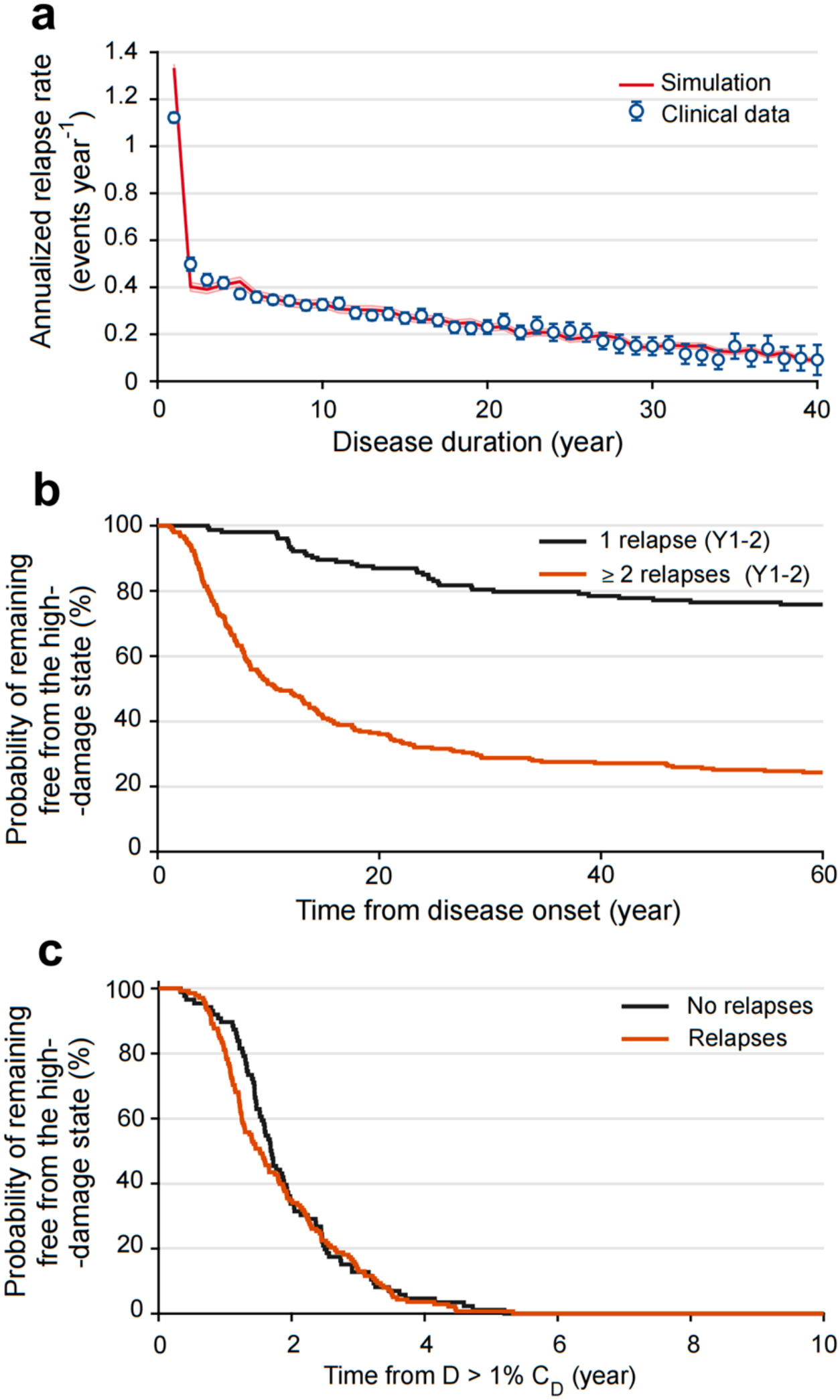
Population-level simulations of annual relapse activity and the probability of remaining free from the high-damage state. (a) Annualized relapse rate as a function of disease duration. The red curve and shaded region denote the mean and standard error of the mean (SEM) across 1000 independent 40-year stochastic trajectories simulated with identical parameters and initial conditions. Blue dots with error bars indicate clinical annualized relapse rates and their standard errors [40]. (b) Kaplan–Meier estimates of the probability of remaining free from the high axonal damage state, with time measured from disease onset. Results are derived from 400 stochastic simulation trajectories in which a subset of parameters follows a log-normal distribution. Estimates are shown for two groups: individuals with fewer than two relapses during the first 2 years after disease onset (153 trajectories) and those with two or more relapses during the same period (247 trajectories). (c) Kaplan–Meier estimates of the probability of remaining free from the high axonal damage state for simulated individuals after axonal damage exceeds 1% of the carrying capacity *C*_d_. These estimates are derived from the same simulation outputs as panel (b). Of the 400 simulated individuals in the full cohort, 175 never reach this damage threshold. Among those crossing the threshold, estimates are provided for two subgroups: individuals with subsequent relapses (138 trajectories) and those without subsequent relapses (87 trajectories). Parameters for (a), except *ρ_e_* = 0.00214, are listed in Supporting information S_1_; Parameters (*a_ed_*, *a_r_*, *d_d_*, *a_g_*, *ρ_e_*, *a_ge_*, *ρ_d_*) with lognormal distributions are listed in Supporting information Table S_2_, with other parameters given in Supporting information Table S_1_.

We further incorporated inter-individual heterogeneity by assuming that a set of selected parameters (*a_ed_*, *a_r_*, *d_d_*, *a_g_*, *ρ_e_*, *a_ge_*, *ρ_d_*) followed log-normal distributions, with distribution ranges spanning the bistable region as well as the low- and high-damage monostable regions. Stochastic simulations were carried out for a population of 400 individuals over a 60-year period. From the simulation results, we calculated, across the 60-year timeframe, the probability of remaining free from high axonal damage for two groups: individuals with fewer than two relapses and those with two or more relapses during the first 2 years after disease onset. Figure 6b shows that individuals with ≥ 2 early relapses have an elevated probability of transitioning to the high-damage state and that the time required to reach this state is significantly shorter. In Figure 6b, the black and red lines plateau at a non-zero level rather than declining toward zero. This occurs because a subset of the simulated population has parameters lying within or close to the low-state monostable regime; these individuals correspond to patients with benign MS and do not transition to SPMS. On the base of the simulation results, we further computed the probability of remaining free from high axonal damage after an individual’s axonal damage exceeds 1% of the carrying capacity (*C*_d_ in Eq. 5) during disease progression. After the time point at which damage reaches this threshold, the simulated cohort is split into two groups: those who experience relapses thereafter and those who do not. The results are presented in Fig. 6c, demonstrating that once axonal damage reaches the threshold, the occurrence of relapses exerts relatively little influence on progressive disease worsening. These results are qualitatively consistent with clinical observations that frequent relapses during the first 2 years are associated with a higher probability and shorter latency of secondary progression [34], whereas, once progressive disability has become established, subsequent relapses exert relatively little influence on its course [41].

## 4. Discussion

Progression independent of relapse activity (PIRA) has reshaped our understanding of long-term disability accrual in multiple sclerosis. A central unresolved question is why neurological impairment continues to worsen even when overt inflammatory relapses are well controlled or cease entirely. Here, we develop a minimal model that clarifies the dynamical origin of PIRA and establishes a unified mechanistic framework for the heterogeneous clinical spectrum of MS, encompassing RRMS, SPMS, PPMS, and benign MS. The model couples an acute inflammatory module to a slow glial–axonal damage circuit. Dynamically, the negative-feedback loop within the acute inflammatory module generates excitability, whereas the positive-feedback loop of the chronic neurodegenerative damage module produces bistability, alongside low-damage and high-damage monostable states under parameter variation. The core dynamics of MS arise from the coupling between episodic excitability of acute inflammation and the bistable nature of chronic neurodegeneration. Excitability bursts on the fast timescale drive chronic neurodegenerative injury in a pulsed fashion, and the cumulative burden of this injury ultimately alters the excitability of the acute inflammatory module. Simulations within the bistable regime show that relapse-driven inflammatory bursts act as stochastic perturbations that can push the system across the separatrix and toward a high-damage progressive state. Within this dynamical framework, excitable activity confined to the basin of attraction of the low steady state corresponds to RRMS, whereas evolution toward the high steady state upon separatrix crossing corresponds to SPMS. PIRA emerges from the two-stage trajectory of low-to-high state transition within the bistable regime. This provides a dynamical mechanism accounting for why most patients with RRMS eventually transition to SPMS after years of relapsing-remitting disease activity. In addition, the dynamical behavior in the system’s high-damage and low-damage monostable regimes naturally recapitulates PPMS-like and benign MS phenotypes. These correspond clinically, respectively, to the small subset of patients with progressive deterioration from disease onset and the subgroup of patients with persistent RRMS who never convert to SPMS.

The model results show broad consistency with clinical observations. In large cohorts and clinical-trial datasets, disability accumulation can occur in the absence of temporally associated relapses, even in patients classified as having relapsing MS [10,35,36]. The key feature of bistability and the low-to-high damage state transition explains why progressive MS may appear clinically abrupt despite years of subclinical tissue injury. The model further clarifies why early relapses carry prognostic importance yet do not serve as the main drivers of later progression. This aligns with the clinical observation that early relapse burden correlates strongly with earlier disability accrual, while the effect of relapses on the rate of irreversible progression weakens over time [8,9,41]. Our model offers a unified mechanistic account for the diverse clinical phenotypes of MS [42]. A weak chronic damage loop yields relapse-like activity without sustained progression (non-progressive RRMS or benign MS). Concurrent inflammatory excitability and chronic damage feedback produce progressive RRMS or SPMS-like dynamics. Strong chronic damage feedback drives progression even with minimal relapse activity, mimicking PPMS. This is consistent with findings that progression onset depends on age-related vulnerability and reduced tissue resilience, not just prior relapse duration [43,44]. One therapeutic implication of the model is that relapse suppression, while necessary, may become insufficient once chronic damage accumulates beyond a critical threshold. Early interventions may reduce the frequency or magnitude of relapses and prevent transition into the progressive damage state. By contrast, later interventions may need to target the glial–axonal feedback loop itself, for example by mitigating chronic glial activation, oxidative injury, mitochondrial stress, remyelination failure, or axonal vulnerability.

Several limitations should be noted. First, the model is intentionally coarse-grained. The variables (T_e_, T_r_, D, DAMPs, ROS, and G) are not intended to represent precise cell counts or molecular concentrations within a single lesion. Instead, they encapsulate classes of biological processes operating across distinct spatial and temporal scales. Second, the model does not explicitly incorporate lesion anatomy, blood–brain barrier permeability, meningeal inflammation, B-cell follicles, heterogeneity of remyelination, spinal cord involvement, or regional variation in functional reserve. These processes are known to modulate disease progression and may reshape the damage landscape. Third, parameter values are not patient-specific at this stage. The present analysis is therefore best interpreted as a proof-of-principle dynamical account rather than a calibrated clinical prediction tool. Future extensions will integrate longitudinal MRI, serum biomarkers, treatment exposure, age, and individual relapse histories to test whether separatrix-like transitions can be inferred from real-world clinical data.

## 5. Materials and Methods

Model parameters were estimated from published experimental measurements and clinical relapse data. T-cell densities and regulatory T-cell turnover rates were used to constrain the magnitudes and timescales of the acute inflammatory module (*C*_e_, *a*_e0_, *ρ*_e_, *a*_r_, and *d*_r_) [33,45]. Parameters for DAMPs and ROS clearance (*d*_p_ and *d*_s_, respectively) were informed by the timescales of cerebrospinal fluid turnover and H_2_O_2_ clearance, respectively [46,47], whereas parameters (*a*_g_, *d*_g_, *C*_d_, and *d*_d_) describing glia and axonal damage were informed by experimental measurement on glial turnover, axon counts, and axonal metabolic recovery [48–50]. The remaining parameters (*δ*_e_, *K*_p_, *δ*_p_, *a*_p_, *a*_sd_, and *a*_sg_) were selected by using constraints on steady-state fluxes, stability of the low-inflammation steady state, and fast and slow timescales. Noise intensity *D*_noise_ and selected parameters (*ρ*_d_, *a*_ed_, and *a*_ge_) associated with chronic damage were calibrated against clinical relapse data. The detailed parameter rationale and estimation procedures are provided in Supporting information. In this paper, The ODEs were solved numerically using Python 3.9.9 and MATLAB R2025b.

Figures 2e and 2f were generated by performing 1000 independent stochastic simulation runs of the acute inflammatory module, each initialized at the low-inflammation steady state, with effector T cells driven by Gaussian white noise of intensity *D*_noise_ = 85. A relapse event was defined as the first upward crossing of *T_e_*= 8,000 cells μL⁻¹, and the corresponding first-passage time was recorded. Simulations without an event within 30 months were right-censored at the end of the observation period. Event-free probabilities in Figure 2E and cumulative hazards in Figure 2F were estimated using the Kaplan–Meier and Nelson–Aalen estimators, respectively, for comparison with clinical data on intervals between consecutive relapses [20].

In generation of Figure 6a, the disease-duration-dependent annualized relapse rates were used as the calibration target [40] to selected chronic damage-related parameters of the full model. A noise intensity of *D*_noise_ = 60 was used, and 1,000 virtual patients were simulated using identical parameters (Supporting information Tables S_1_). Relapse events were identified by using the same threshold-crossing criterion as in Figure 2. Follow-up was divided into consecutive 1-year intervals from disease onset, and the annualized relapse rate in each interval was calculated as the total number of events divided by the total person-years of observation. For Figures 6b and 6c, we used an identical cohort of 400 virtual patients with heterogeneous parameters, each assigned an independent random seed and simulated for up to 60 years. Individual parameter (*a_ed_*, *a_r_*, *d_d_*, *a_g_*, *ρ_e_*, *a_ge_*, *ρ_d_*) were sampled independently from lognormal distributions with arithmetic means equal to the corresponding baseline values and then truncated (see Supporting information Table S_2_). Before truncation, the coefficients of variation (CV) of *a_ed_*, *a_r_*, *d_d_*, *a_g_*, *ρ_e_*, and *a_ge_* were set to 0.10, and that of *ρ_d_* was set to 0.90; the values were restricted to 0.70–1.35 and 0.1–10 times the corresponding baseline values, respectively. The dispersion of *ρ_d_* was selected with reference to the clinical distribution of the time to progression from a score of 4 to 6 on the Expanded Disability Status Scale (EDSS) [41]. In Figures 6b and 6c, entry into the sustained high-damage state served as the endpoint event, defined as [D] being at or above 0.50-fold C_d_ over one consecutive year, where the intra-interval max–min difference ≤ 0.03-fold C_d_ and the absolute start–end difference ≤ 0.01-fold C_d_. Patients who did not reach the endpoint within 60 years were right-censored. In Figure 6b, disease onset was set as time zero, and patients were grouped according to whether they experienced 1 or at least 2 cumulative relapse events during the first 2 years after disease onset. Kaplan–Meier curves for remaining free of sustained high damage were estimated for each group. In Figure 6c, the time origin was aligned to the crossing of an early damage threshold (0.01-fold *C_d_*). After [D] first exceeded the threshold, it was required to remain above the threshold for 1 year, with the net change over that interval being positive. The beginning of the interval was recorded as the threshold-crossing time, and patients without a confirmed crossing were excluded. Patients were grouped according to whether any relapse event occurred between that time and the endpoint or censoring, and Kaplan–Meier curves were estimated using time elapsed since the threshold crossing.

## Data availability

The source code and data used to produce the results and analyses in this manuscript are available on GitHub at https://github.com/JerryWong913/PMS

## Author Contributions

**Conceptualization**: Hongli Wang, Xinyang Weng, Qi Ouyang.

**Formal analysis**: Xinyang Weng, Hongli Wang.

**Funding acquisition**: Hongli Wang, Qi Ouyang.

**Investigation**: Xinyang Weng.

**Methodology**: Xinyang Weng, Hongli Wang, Qi Ouyang.

**Software**: Xinyang Weng.

**Supervision**: Hongli Wang, Qi Ouyang

**Validation**: Xinyang Weng, Hongli Wang.

**Visualization**: Xinyang Weng.

**Writing – original draft**: Xinyang Weng.

**Writing – review & editing**: Hongli Wang, Xinyang Weng.

## Supporting information

**Text S_1_.** Parameter rationale and derivation.

**Table S_1_.** Parameter names and values used in the model.

**Table S_2_.** Parameters with log-normal distribution used in Figure 6b and Figure 6c.

## References

1. Filippi M, Bar-Or A, Piehl F, Preziosa P, Solari A, Vukusic S, et al. Multiple sclerosis. Nat Rev Dis Primers. 2018;4(1): 43. 10.1038/s41572-018-0041-4 PMID: 30410033

2. Jakimovski D, Bittner S, Zivadinov R, Morrow SA, Benedict RH, Zipp F, et al. Multiple sclerosis. Lancet. 2024;403(10422): 183–202. 10.1016/S0140-6736(23)01473-3 PMID: 37949093

3. Polman CH, O’Connor PW, Havrdova E, Hutchinson M, Kappos L, Miller DH, et al. A randomized, placebo-controlled trial of natalizumab for relapsing multiple sclerosis. N Engl J Med. 2006;354(9): 899–910. 10.1056/NEJMoa044397 PMID: 16510744

4. Hauser SL, Bar-Or A, Comi G, Giovannoni G, Hartung HP, Hemmer B, et al. Ocrelizumab versus interferon beta-1a in relapsing multiple sclerosis. N Engl J Med. 2017;376(3): 221–234. 10.1056/NEJMoa1601277 PMID: 28002679

5. Lassmann H, van Horssen J, Mahad D. Progressive multiple sclerosis: pathology and pathogenesis. Nat Rev Neurol. 2012;8(11): 647–656. 10.1038/nrneurol.2012.168 PMID: 23007702

6. Healy LM, Stratton JA, Kuhlmann T, Antel J. The role of glial cells in multiple sclerosis disease progression. Nat Rev Neurol. 2022;18(4): 237–248. 10.1038/s41582-022-00624-x PMID: 35190704

7. Tremlett H, Zhao Y, Joseph J, Devonshire V; UBCMS Clinic Neurologists. Relapses in multiple sclerosis are age- and time-dependent. J Neurol Neurosurg Psychiatry. 2008;79(12): 1368–1374. 10.1136/jnnp.2008.145805 PMID: 18535026

8. Confavreux C, Vukusic S, Adeleine P. Early clinical predictors and progression of irreversible disability in multiple sclerosis: an amnesic process. Brain. 2003;126(4): 770–782. 10.1093/brain/awg081 PMID: 12615637

9. Tremlett H, Yousefi M, Devonshire V, Rieckmann P, Zhao Y; UBC Neurologists. Impact of multiple sclerosis relapses on progression diminishes with time. Neurology. 2009;73(20): 1616–1623. 10.1212/WNL.0b013e3181c1e44f PMID: 19890070

10. Portaccio E, Bellinvia A, Fonderico M, Pastò L, Razzolini L, Totaro R, et al. Progression is independent of relapse activity in early multiple sclerosis: a real-life cohort study. Brain. 2022;145(8): 2796–2805. 10.1093/brain/awac111 PMID: 35325059

11. Tur C, Carbonell-Mirabent P, Cobo-Calvo Á, Otero-Romero S, Arrambide G, Midaglia L, et al. Association of early progression independent of relapse activity with long-term disability after a first demyelinating event in multiple sclerosis. JAMA Neurol. 2023;80(2): 151–160. 10.1001/jamaneurol.2022.4655 PMID: 36534392

12. Woo MS, Engler JB, Friese MA. The neuropathobiology of multiple sclerosis. Nat Rev Neurosci. 2024;25(7): 493–513. 10.1038/s41583-024-00823-z PMID: 38789516

13. Vélez de Mendizábal N, Carneiro J, Solé RV, Goñi J, Bragard J, Martinez-Forero I, et al. Modeling the effector-regulatory T cell cross-regulation reveals the intrinsic character of relapses in multiple sclerosis. BMC Syst Biol. 2011;5(1): 114. 10.1186/1752-0509-5-114 PMID: 21762505

14. Martinez-Pasamar S, Abad E, Moreno B, Velez de Mendizabal N, Martinez-Forero I, Garcia-Ojalvo J, et al. Dynamic cross-regulation of antigen-specific effector and regulatory T cell subpopulations and microglia in brain autoimmunity. BMC Syst Biol. 2013;7(1): 34. 10.1186/1752-0509-7-34 PMID: 23618467

15. Pennisi M, Rajput AM, Toldo L, Pappalardo F. Agent based modeling of Treg-Teff cross regulation in relapsing-remitting multiple sclerosis. BMC Bioinformatics. 2013;14(Suppl 16): S9. 10.1186/1471-2105-14-S16-S9 PMID: 24564794

16. Pernice S, Follia L, Maglione A, Pennisi M, Pappalardo F, Novelli F, et al. Computational modeling of the immune response in multiple sclerosis using epimod framework. BMC Bioinformatics. 2020;21(Suppl 17): 550. 10.1186/s12859-020-03823-9 PMID: 33308135

17. Khonsari RH, Calvez V. The origins of concentric demyelination: self-organization in the human brain. PLoS One. 2007;2(1): e150. 10.1371/journal.pone.0000150 PMID: 17225855

18. Kotelnikova E, Kiani NA, Abad E, Martinez-Lapiscina EH, Andorra M, Zubizarreta I, et al. Dynamics and heterogeneity of brain damage in multiple sclerosis. PLoS Comput Biol. 2017;13(10): e1005757. 10.1371/journal.pcbi.1005757 PMID: 29073203

19. Moise N, Friedman A. A mathematical model of the multiple sclerosis plaque. J Theor Biol. 2021;512: 110532. 10.1016/j.jtbi.2020.110532 PMID: 33152395

20. Lebel Y, Milo T, Bar A, Mayo A, Alon U. Excitable dynamics of flares and relapses in autoimmune diseases. iScience. 2023;26(11): 108084. 10.1016/j.isci.2023.108084 PMID: 37915612

21. Absinta M, Maric D, Gharagozloo M, Garton T, Smith MD, Jin J, et al. A lymphocyte–microglia–astrocyte axis in chronic active multiple sclerosis. Nature. 2021;597(7878): 709-714. 10.1038/s41586-021-03892-7 PMID: 34497421

22. Kutzelnigg A, Lucchinetti CF, Stadelmann C, Brück W, Rauschka H, Bergmann M, et al. Cortical demyelination and diffuse white matter injury in multiple sclerosis. Brain. 2005;128(11): 2705–2712. 10.1093/brain/awh641 PMID: 16230320

23. Dutta R, McDonough J, Yin X, Peterson J, Chang A, Torres T, et al. Mitochondrial dysfunction as a cause of axonal degeneration in multiple sclerosis patients. Ann Neurol. 2006;59(3): 478–489. 10.1002/ana.20736 PMID: 16392116

24. Haider L, Fischer MT, Frischer JM, Bauer J, Höftberger R, Botond G, et al. Oxidative damage in multiple sclerosis lesions. Brain. 2011;134(7): 1914–1924. 10.1093/brain/awr128 PMID: 21653539

25. Schattling B, Steinbach K, Thies E, Kruse M, Menigoz A, Ufer F, et al. TRPM4 cation channel mediates axonal and neuronal degeneration in experimental autoimmune encephalomyelitis and multiple sclerosis. Nat Med. 2012;18(12): 1805–1811. 10.1038/nm.3015 PMID: 23160238

26. Schirmer L, Velmeshev D, Holmqvist S, Kaufmann M, Werneburg S, Jung D, et al. Neuronal vulnerability and multilineage diversity in multiple sclerosis. Nature. 2019;573(7772): 75-82. 10.1038/s41586-019-1404-z PMID: 31316211

27. Tai YH, Engels D, Locatelli G, Emmanouilidis I, Fecher C, Theodorou D, et al. Targeting the TCA cycle can ameliorate widespread axonal energy deficiency in neuroinflammatory lesions. Nat Metab. 2023;5(8): 1364–1381. 10.1038/s42255-023-00838-3 PMID: 37430025

28. Jing X, Yao Y, Wu D, Hong H, Feng X, Xu N, et al. IFP35 family proteins promote neuroinflammation and multiple sclerosis. Proc Natl Acad Sci U S A. 2021;118(32): e2102642118. 10.1073/pnas.2102642118 PMID: 34362845

29. Lassmann H, van Horssen J. Oxidative stress and its impact on neurons and glia in multiple sclerosis lesions. Biochim Biophys Acta. 2016;1862(3): 506–510. 10.1016/j.bbadis.2015.09.018 PMID: 26432481

30. Babbe H, Roers A, Waisman A, Lassmann H, Goebels N, Hohlfeld R, et al. Clonal expansions of CD8(+) T cells dominate the T cell infiltrate in active multiple sclerosis lesions as shown by micromanipulation and single cell polymerase chain reaction. J Exp Med. 2000;192(3): 393–404. 10.1084/jem.192.3.393 PMID: 10934227

31. McGeachy MJ, Stephens LA, Anderton SM. Natural recovery and protection from autoimmune encephalomyelitis: contribution of CD4+CD25+ regulatory cells within the central nervous system. J Immunol. 2005;175(5): 3025–3032. 10.4049/jimmunol.175.5.3025 PMID: 16116190

32. O’Connor RA, Malpass KH, Anderton SM. The inflamed central nervous system drives the activation and rapid proliferation of Foxp3+ regulatory T cells. J Immunol. 2007;179(2): 958–966. 10.4049/jimmunol.179.2.958 PMID: 17617587

33. Machado-Santos J, Saji E, Tröscher AR, Paunovic M, Liblau R, Gabriely G, et al. The compartmentalized inflammatory response in the multiple sclerosis brain is composed of tissue-resident CD8+ T lymphocytes and B cells. Brain. 2018;141(7): 2066–2082. 10.1093/brain/awy151 PMID: 29873694

34. Scalfari A, Neuhaus A, Degenhardt A, Rice GP, Muraro PA, Daumer M, et al. The natural history of multiple sclerosis, a geographically based study 10: relapses and long-term disability. Brain. 2010;133(7): 1914–1929. 10.1093/brain/awq118 PMID: 20534650

35. Kappos L, Wolinsky JS, Giovannoni G, Arnold DL, Wang Q, Bernasconi C, et al. Contribution of relapse-independent progression vs relapse-associated worsening to overall confirmed disability accumulation in typical relapsing multiple sclerosis in a pooled analysis of 2 randomized clinical trials. JAMA Neurol. 2020;77(9): 1132–1140. 10.1001/jamaneurol.2020.1568 PMID: 32511687

36. Cree BAC, Hollenbach JA, Bove R, Kirkish G, Sacco S, Caverzasi E, et al. Silent progression in disease activity–free relapsing multiple sclerosis. Ann Neurol. 2019;85(5): 653–666. 10.1002/ana.25463 PMID: 30851128

37. Preziosa P, Pagani E, Meani A, Moiola L, Rodegher M, Filippi M, et al. Slowly expanding lesions predict 9-year multiple sclerosis disease progression. Neurol Neuroimmunol Neuroinflamm. 2022;9(2): e1139. 10.1212/NXI.0000000000001139 PMID: 35105685

38. Ontaneda D, Thompson AJ, Fox RJ, Cohen JA. Progressive multiple sclerosis: prospects for disease therapy, repair, and restoration of function. Lancet. 2017;389(10076): 1357–1366. 10.1016/S0140-6736(16)31320-4 PMID: 27889191

39. Skoog B, Runmarker B, Winblad S, Ekholm S, Andersen O. A representative cohort of patients with non-progressive multiple sclerosis at the age of normal life expectancy. Brain. 2012;135(3): 900–911. 10.1093/brain/awr336 PMID: 22366800

40. Kalincik T, Vivek V, Jokubaitis V, Lechner-Scott J, Trojano M, Izquierdo G, et al. Sex as a determinant of relapse incidence and progressive course of multiple sclerosis. Brain. 2013;136(12): 3609–3617. 10.1093/brain/awt281 PMID: 24142147

41. Confavreux C, Vukusic S, Moreau T, Adeleine P. Relapses and progression of disability in multiple sclerosis. N Engl J Med. 2000;343(20): 1430–1438. 10.1056/NEJM200011163432001 PMID: 11078767

42. Kuhlmann T, Moccia M, Coetzee T, Cohen JA, Correale J, Graves J, et al. Multiple sclerosis progression: time for a new mechanism-driven framework. Lancet Neurol. 2023;22(1): 78–88. 10.1016/S1474-4422(22)00289-7 PMID: 36410373

43. Tutuncu M, Tang J, Zeid NA, Kale N, Crusan DJ, Atkinson EJ, et al. Onset of progressive phase is an age-dependent clinical milestone in multiple sclerosis. Mult Scler. 2013;19(2): 188–198. 10.1177/1352458512451510 PMID: 22736750

44. Goldschmidt T, Antel J, König FB, Brück W, Kuhlmann T. Remyelination capacity of the MS brain decreases with disease chronicity. Neurology. 2009;72(22): 1914–1921. 10.1212/WNL.0b013e3181a8260a PMID: 19487649

45. Vukmanovic-Stejic M, Zhang Y, Cook JE, Fletcher JM, McQuaid A, Masters JE, et al. Human CD4+ CD25hi Foxp3+ regulatory T cells are derived by rapid turnover of memory populations in vivo. J Clin Invest. 2006;116(9): 2423–2433. 10.1172/JCI28941 PMID: 16955142

46. Johanson CE, Duncan JA 3rd, Klinge PM, Brinker T, Stopa EG, Silverberg GD. Multiplicity of cerebrospinal fluid functions: new challenges in health and disease. Cerebrospinal Fluid Res. 2008;5(1): 10. 10.1186/1743-8454-5-10 PMID: 18479516

47. Ledo A, Fernandes E, Salvador A, Laranjinha J, Barbosa RM. In vivo hydrogen peroxide diffusivity in brain tissue supports volume signaling activity. Redox Biol. 2022;50: 102250. 10.1016/j.redox.2022.102250 PMID: 35101799

48. Olmedillas M, Brawek B, Li K, Richter C, Garaschuk O. Plaque vicinity as a hotspot of microglial turnover in a mouse model of Alzheimer’s disease. Glia. 2023;71(12): 2884–2901. 10.1002/glia.24458 PMID: 37596829

49. Duval T, Saliani A, Nami H, Nanci A, Stikov N, Leblond H, et al. Axons morphometry in the human spinal cord. Neuroimage. 2019;185: 119–128. 10.1016/j.neuroimage.2018.10.033 PMID: 30326296

50. Narayanan S, De Stefano N, Francis GS, Arnaoutelis R, Caramanos Z, Collins DL, et al. Axonal metabolic recovery in multiple sclerosis patients treated with interferon beta-1b. J Neurol. 2001;248(11): 979–986. 10.1007/s004150170052 PMID: 11757963

